# Shared genetic networks in neurodevelopmental and congenital heart diseases

**DOI:** 10.64898/2026.11.30.770200

**Authors:** Chikara Takeuchi, Wei-Chen Chen, Sushama Sivakumar, Ashlesha Gogate, Huan Zhao, Yihan Wang, Lei Wang, Yuyan Liu, Mpathi Nzima, Minnie Deng, Anjana Sundarrajan, Jerry Wei Heng Tan, Nikhil V. Munshi, Maria H. Chahrour, Gary C. Hon

**Author notes:** These authors contributed equally (co-first author) (Chikara Takeuchi, Wei-Chen Chen, Sushama Sivakumar). These authors contributed equally (co-second author) (Ashlesha Gogate, Huan Zhao).

## Abstract

Neurodevelopmental disorders (NDDs) and congenital heart disease (CHD) often co-occur^1–17^, but the underlying mechanisms remain unclear. NDD has often been attributed to downstream consequences of impaired cardiac function^18^, but recent studies point to shared genetic architecture^19–21^. To provide experimental support for this idea, we tested the role of transcription factor (TF) pleiotropy across differentiating human neural cells and cardiomyocytes (CMs). We performed CRISPRi Perturb-seq in 596,870 human neurons to identify 258 TFs that significantly reshape the neural transcriptome. Compared with matched CM Perturb-seq data, we find that 72 TFs alter the transcriptome in both lineages. More broadly, 132 of 966 TF perturbations converge on shared gene programs, including 5 of 15 genes that carry *de novo* variants in both NDDs and CHD. Dosage analysis indicates that pleiotropic genes, including LZTR1 and SOX4, retain similar dosage sensitivity across both lineages. Pleiotropic disease genes therefore converge on common gene programs in neurons and CMs, providing experimental support for a shared genetic architecture underlying NDDs and CHD.

## Introduction

Neurodevelopmental disorders (NDDs) and congenital heart disease (CHD) are associated with substantial childhood morbidity and reduced lifespan^2–4^. The genetic architecture of NDDs and CHD is individually complex, and each is associated with a spectrum of rare inherited and *de novo* coding and noncoding variants^5–11^, common noncoding variants^1,12,13^, and rare copy number alterations^14–16^. CHD is the most common birth defect, and a substantial fraction of children with CHD who survive cardiac surgery are subsequently diagnosed with NDDs^2,3,19^. This well-documented association of NDD and CHD has been explained by three potential mechanisms^18–22^: 1) NDD as a secondary consequence of poor heart function, 2) shared environmental factors (e.g. perinatal hypoxia), and 3) shared genetic architecture.

Large-scale sequencing studies suggest that NDD/CHD comorbidity is in part genetic rather than a secondary consequence of cardiac physiology or shared environmental factors^17^. In individuals with CHD, *de novo* variants in genes highly expressed in both the developing heart and the developing brain are specifically enriched in the subset of patients who also have neurodevelopmental impairment, and chromatin modifiers and transcriptional regulators are among the most prominent gene classes affected^11,17^. Rare variant studies in developmental disorders more broadly converge on the same classes of genes^23–26^. A single regulator can be reported in both disease cohorts: for example, *de novo* variants in *SMAD4* are found in NDD and CHD sequencing studies, and *LZTR1* variants cause Noonan syndrome, in which cardiac and neurodevelopmental features co-occur^11,17,27^. Thus, an emerging theme is that convergent molecular networks help explain shared genetic risk in NDD and CHD^19,28^. Aside from a handful of candidate genes^19,29^, it remains unclear whether the shared genetic architecture hypothesis in NDD/CHD is broadly applicable.

Most transcription factors (TFs) are cell-type specific in their expression and thus contribute to cell-type specific gene programs. In contrast, pleiotropic TFs are expressed in multiple cell types, but their impact on the regulation of shared and tissue-specific gene programs is unclear. This question is particularly relevant where developmental disorders co-occur. While human genetics provides a compendium of shared regulators, it does not resolve which cell types a genetic variant acts within, whether the affected downstream programs are the same in each cell type, or how much expression must be lost before a phenotype emerges. Answering these questions requires perturbing the same regulators in matched human cell types and reading out the transcriptome at scale, which is not tractable with one-gene-at-a-time models.

Here, to understand the roles of pleiotropic TFs in regulating developmental networks and disease, we map shared and cell-type-specific transcriptional regulation during neural and cardiac differentiation. We performed CRISPRi Perturb-seq targeting 1,983 transcriptional regulators during stem cell-derived neural differentiation. We identified 258 regulators with significant effects on neural transcriptional states, enriched for autism spectrum disorder (ASD)-associated genes, and identified convergent targets of gene programs by disease-relevant TFs. Comparison with Perturb-seq data from stem cell-derived cardiomyocytes (CMs) revealed regulators, including ZNF292, that affect shared downstream gene programs in both lineages. In contrast, transposable element (TE) responses were largely cell-type-specific. Finally, analysis of a subset of regulators revealed similar dosage responses across the two lineages, including dosage sensitivity of disease-associated regulators. Together, these findings reveal shared and context-dependent effects of transcriptional regulator perturbation across neural and cardiac development.

## Results

### A transcription factor Perturb-seq atlas of human neural differentiation

To define the impact of TFs on the networks of early human neuronal development, we performed CRISPRi Perturb-seq targeting 1,983 TFs during stem cell differentiation to neuronal precursors, yielding 596,870 high-quality cells post-filtering (median 3,659 UMI per cell) (**Figure 1a, Supplementary Table 1**). We identified 49 targeted promoters with complete guide RNA (gRNA) drop-outs (2.2%) enriched in cell-cycle related transcription factors (*MYBL2*, *CENPA*, *TFDP1*, *PTTG1*) and general transcription factors (*GTF2B*, *GTF3C3*, *TAF1*) (**Extended Data Fig. 1a**, **Supplementary Table 2**). At the guide level, 11,339 of 13,260 sgRNAs (85.5%) were recovered in at least one cell. Sequenced cells represent a continuum of differentiation from neural progenitors (PAX6+/OTX2+) to immature neurons (DCX+/TUBB3+) (**Figure 1b**). On-target CRISPRi repression efficiency was high (median 77.9% knockdown) (**Extended Data Fig. 1b**), establishing a dataset of sufficient depth and perturbation efficiency to resolve TF function during neural differentiation.

**Figure 1:**
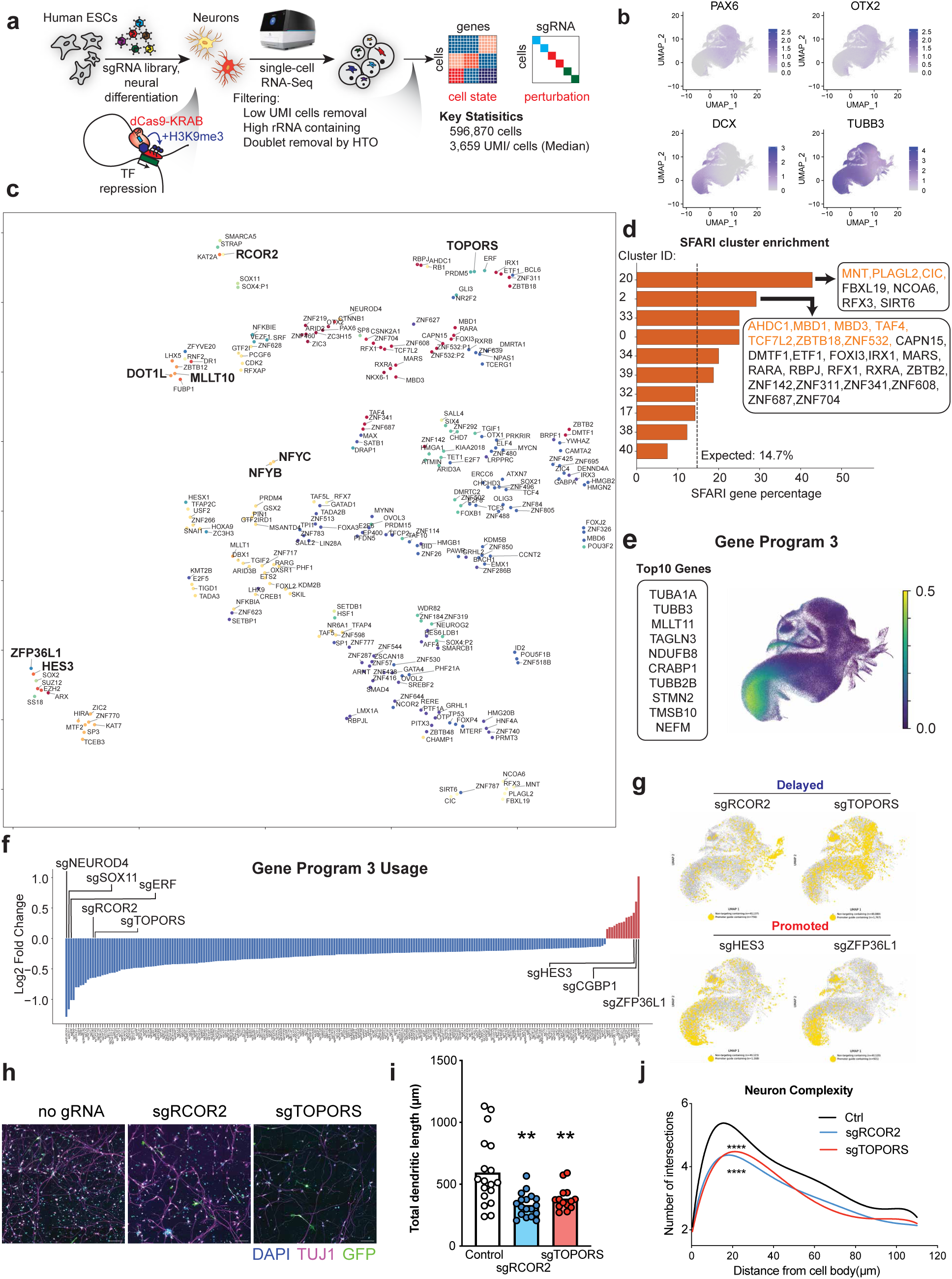
A functional atlas of transcriptional regulation during human neural differentiation. a. Schematic of the TF Perturb-Seq experiment and analysis workflow during neural differentiation of human embryonic stem cells. Following quality control, 596,870 cells were retained, with a median of 3,659 UMIs per cell. b. Feature plots showing normalized expression of PAX6, OTX2, DCX, and TUBB3 on the UMAP embedding. c. t-SNE embedding of significant TF perturbations. Each dot represents a perturbation, and colors indicate clusters. Target genes are labeled. d. Enrichment of SFARI genes in perturbation clusters. The dashed line indicates the expected SFARI gene fraction among significant TFs. Genes in the highlighted cluster are listed, with SFARI genes shown in orange. e. Top 10 genes in Gene Program 3 (GP3) and a feature plot showing GP3 usage on the UMAP embedding. Color indicates program usage. f. Effects of TF perturbations on GP3 usage relative to non-targeting perturbations (FDR<0.05). Bars indicate log2 fold change; red and blue indicate increased and decreased usage, respectively. Selected TFs are labeled. g. Distribution of cells carrying sgRNAs targeting RCOR2, TOPORS (Upper), HES3, ZFP36L1 (Lower) on the UMAP embedding. Perturbed cells are highlighted in yellow. h. Representative immunofluorescence images of Ctrl, *RCOR2* KD, and *TOPORS* KD neurons showing GFP, the neuronal marker TUJ1, and DAPI. Scale bars, 100 μm. i. Quantification of total dendritic length showing a significant decrease in *RCOR2* KD neurons (*P* = 0.0011; n = 18 Ctrl, 18 Perturbed) and *TOPORS* KD neurons (*P* = 0.0069; n = 18 Ctrl, 14 Perturbed). Values are mean ± SEM. Data were analyzed using two-sided unpaired t-test (*TOPORS*) or Welch’s t-test (*RCOR2*) j. Sholl analysis showing a significant decrease in the complexity of *RCOR2* KD neurons (*P* <0.0001; n = 18 Ctrl, 15 Perturbed) and *TOPORS* KD neurons (*P* <0.0001; n = 18 Ctrl, 13 Perturbed). Data were analyzed using two-way ANOVA.

Energy distance analysis identified 258 TFs with significant transcriptome-wide phenotypes (**Extended Data Fig. 1c, Supplementary Tables 3 and 4**). By comparing energy distance across each pair of hits, we derived a TF embedding that captures well-known TF-TF interactions including members of the DOT1L complex^30^ (*DOT1L*, *MLLT10*) and the NFYB-NFYC complex^31^ (**Figure 1c**). Notably, energy distance hits are enriched in known disease genes: among 179 ASD-associated TFs in SFARI^32^, 38 significantly impacted the transcriptome (enrichment 1.57 fold, p=1.9E-3, hypergeometric test) (**Extended Data Fig. 1d,e**). This enrichment was strongest for the ASD gene set. Hits were enriched 1.37-fold among pan-system developmental disease genes in DECIPHER Developmental disorder genes^33^ (62/334), and showed no enrichment among nervous system development genes in BrainSpan Nervous system development genes^34^ (38/306), which fell below the 13.5% hit rate across all tested TFs. Several TF clusters, including clusters 2 (p=0.044) and 20 (p=0.068), showed modest enrichment for SFARI ASD-associated TFs (**Figure 1d**); the equivalent cluster-level analyses for DECIPHER^33^ and BrainSpan^34^ are shown in **Extended Data Fig. 1f**. The clustering of ASD-associated TFs with TFs not currently associated with ASD suggests that the unannotated members of these clusters converge on the same differentiation programs.

### TF perturbations bidirectionally shift the pace of neuronal differentiation

We next analyzed gene expression changes in neural differentiation following TF knockdown. Among gene expression programs defined by co-expression, Gene Program 3 (GP3) is dominated by neuronal cytoskeletal transcripts, including *TUBA1A*, *TUBB3*, *TUBB2B*, *STMN2*, and *MLLT11* (**Figure 1e, Supplementary Table 5, Supplementary Data 1**), which are neural differentiation markers. By quantifying GP3 usage, we found that perturbation of the proneural TFs *NEUROD4* and *SOX11* decreased GP3 usage, whereas perturbation of the neuronal differentiation repressors *ZFP36L1* and *HES3*^35,36^ increased it (**Figure 1f**). Notably, we also identified genes phenocopying these established regulators upon CRISPRi knockdown, including the REST co-repressor *RCOR2* and the ubiquitin ligase *TOPORS* (**Figure 1f,g**). We quantified perturbation-induced shifts in cell population among PAX6+/OTX2+ neural progenitor cells, DCX+/TUBB3+ immature cortical neurons, and an intermediate population expressing both sets of markers (**Extended Data Fig. 2a,b**). We identified 23 perturbations that significantly altered the composition of all three clusters (**Extended Data Fig. 2c**), of which 19 shifted cells toward the progenitor state and 4 toward the immature neuron state, consistent with delayed and promoted differentiation respectively; most overlap the GP3 regulators identified above. Together, these findings identify TFs whose loss accelerates or delays neuronal differentiation in opposite directions.

To independently validate *RCOR2* and *TOPORS* as regulators of neuronal differentiation, we generated individual CRISPRi knockdown (KD) cell lines. qRT-PCR analysis confirmed efficient on-target repression of *RCOR2* and *TOPORS* and the expected regulation of downstream targets, *FOXG1* upregulated and *GRIA3* downregulated upon *RCOR2* KD, *FOXB1* upregulated and *CABP7* downregulated upon *TOPORS* KD (**Extended Data Fig. 2d**). Assessing neuronal morphology, we found that neurons derived from *RCOR2* KD and *TOPORS* KD cells exhibited significant reductions in both total dendritic length (p=0.0011 and p=0.0069) and in dendritic complexity by Sholl analysis (both p<0.0001) compared with control neurons (**Figure 1h-j, Extended Data Fig. 2e**). *RCOR2* and *TOPORS* therefore regulate both neuronal differentiation and morphological maturation, neither role has previously been reported for *TOPORS*.

### ASD-associated TFs converge on the non-coding RNA *DLX6-AS1*

The analyses above highlight the convergent impact of TFs on transcriptome-wide phenotypes in neuronal differentiation. To resolve the genes and programs regulated by these TFs, we defined GPs^37^ and statistically associated perturbations with programs, focusing on ASD-related TFs from SFARI (**Figure 2a, Extended Data Fig. 3a**). Our analysis highlighted one gene program (GP33) that is convergently regulated by 7 ASD-associated TFs (*CHAMP1*, *DLX2*, *DLX3*, *GLI3*, *MBD1*, *ZBTB21*, *ZNF292*) (**Figure 2b**). Although GP33 was not the program with the single largest number of SFARI regulators, we focused on it because its constituent genes form a coherent, developmentally interpretable module. The top 2 genes of GP33 are *DLX5* and the long non-coding RNA (lncRNA) *DLX6-AS1*, which acts in cis on the neighboring *DLX5* genes that specify GABAergic interneurons (**Figure 2c**)^38,39^. *DLX6-AS1* is highly upregulated in ASD patient-derived telencephalic organoids^40^.

**Figure 2:**
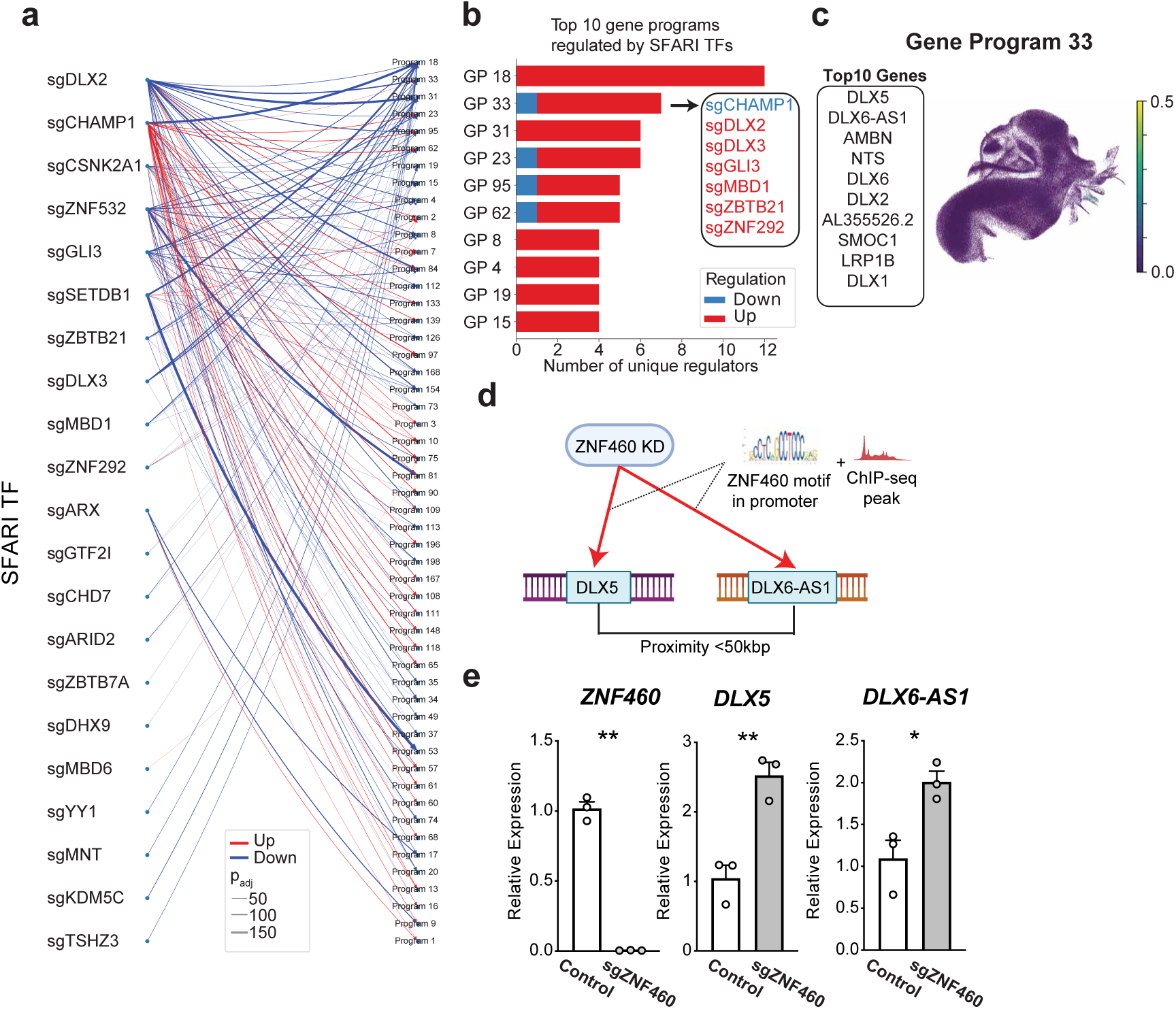
Autism-associated regulators converge on a DLX-associated gene program. a. network connecting SFARI TF perturbations with significantly affected gene programs (FDR < 1E-10 and |log2(Fold Change)|>0.5, see **Extended Data** Fig. 3a). Red and blue edges indicate increased and decreased program usage following perturbation, respectively. b. Top 10 gene programs ranked by the number of unique SFARI TF regulators. Red and blue segments indicate regulators whose perturbation increases or decreases program usage, respectively. GP33 is highlighted for further analysis. c. Top 10 genes in GP33 and a feature plot showing GP33 usage on the UMAP embedding. Color indicates program usage. d. Schematic of candidate regulatory relationships linking ZNF460 with DLX5 and DLX6-AS1, integrating promoter motif, ChIP-seq, genomic proximity, and perturbation evidence. e. qPCR analysis of ZNF460 KD in hES cell-derived neurons. Relative expression levels of ZNF460 (left; **P = 0.0023), DLX5 (middle; **P = 0.0050), and DLX6-AS1 (right; *P = 0.0222). Data are mean ± SEM (n = 3 per group). P values were calculated using two-sided Welch’s t-test (ZNF460) or two-sided unpaired Student’s t-tests (DLX5 and DLX6-AS1).

In addition to SFARI ASD-associated TFs regulating this neuronal program, our analysis found that GP33 is also regulated by *ZNF460*, a recently identified regulator of ASD risk genes^41^ (**Supplementary Data 1**). Analysis of public ENCODE ChIP-Seq data showed *ZNF460* occupancy at the *DLX6-AS1* locus in HepG2 cells (**Extended Data Fig. 3b**). These data suggest that *ZNF460* binds *DLX6-AS1*, which may itself act as an enhancer for its proximal co-regulated gene *DLX5* (**Figure 2d**). Analysis of scRNA-seq data from human prenatal and postnatal cortex^42^ showed that *DLX5* and *DLX6-AS1* are highly expressed in interneurons but that expression of *ZNF460* does not overlap with these *DLX5*/*DLX6-AS1* positive cells (**Extended Data Fig. 3c**). This mutually exclusive expression pattern is consistent with *ZNF460*-mediated repression of *DLX5*/*DLX6-AS1* in fetal human development. To validate these findings, we independently generated *ZNF460* CRISPRi cells and differentiated them to neurons, confirming upregulation of *DLX5* (2.3-fold, p=0.0050) and *DLX6-AS1* (2.0-fold, p=0.0222) upon *ZNF460* KD (**Figure 2e**). Overall, these results suggest that *DLX6-AS1* and the *DLX* program containing it are a point of convergent transcriptional regulation by multiple ASD risk TFs.

### Pleiotropic TFs in CHD/NDD convergently regulate shared genes in CMs and neurons

We previously performed TF Perturb-seq during CM differentiation using the same library and analysis pipeline^43^. We compared the two datasets to ask which TFs control shared gene programs in both lineages, and whether these common TFs contribute to the shared genetic architecture of CHD/NDD (**Figure 3a**).

**Figure 3:**
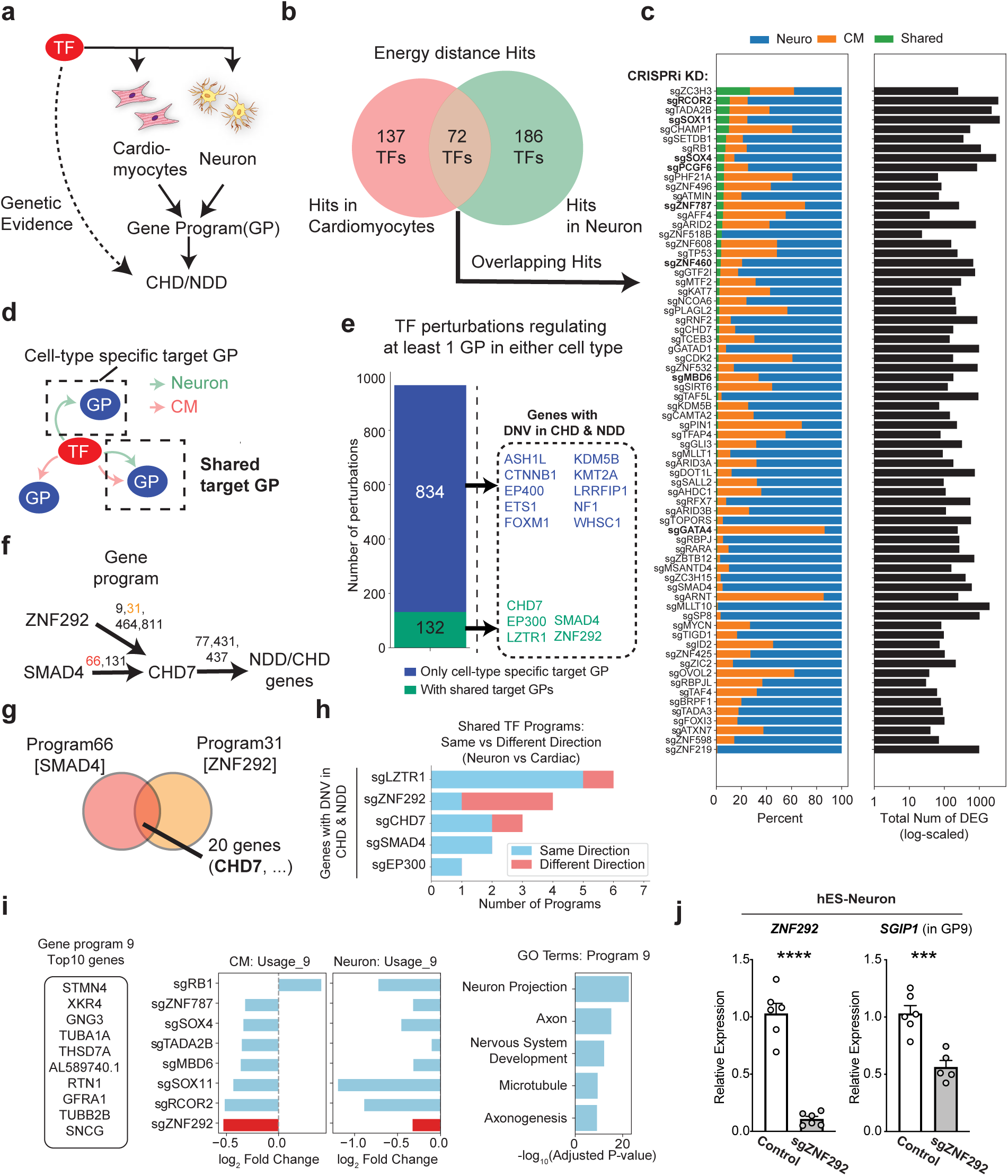
Disease-associated regulators converge on shared neural and cardiac gene programs. a. Schematic of the overview linking genetic evidence of congenital heart disease (CHD) and neurodevelopmental disorders (NDDs) to cell types and gene program regulations. b. Overlap of significant TF hits identified by energy-distance analysis in cardiomyocytes and neurons. The screens share 72 TFs, with 137 cardiomyocyte-specific and 186 neuron-specific hits. c. Comparison of differentially expressed genes (DEGs) for shared TF hits. Stacked bars show the proportions of neuron-specific, cardiomyocyte-specific, and shared DEGs; black bars show total DEG counts on a logarithmic scale. d. Schematic of the definition on shared target GPs and cell-type specific target GPs. e. (Left) Bar plot of the TFs with at least 1 shared target GPs (green) or no shared target GPs (blue). (Right) Genes with de novo variants in CHD/NDD within each category. f. Proposed regulatory relationships linking ZNF292 and SMAD4 to CHD7 through associated gene programs, and linking CHD7-associated programs to ASD/CHD genes. g. Overlap of genes in GP31 associated with ZNF292, GP66 associated with SMAD4. h. Numbers of shared gene programs affected in the same or different directions by selected TFs associated with NDDs and CHD. Blue indicates concordant changes in program usage; pink indicates discordant changes. i. (Left) Top 10 genes in the shared GP9. (Middle) Changes in GP9 usage after selected TF perturbations in CMs and neurons. (Right) Gene Ontology enrichment of GP9 genes. ZNF292 is highlighted. j. qPCR analysis of ZNF292 knockdown (KD) in hES cell-derived neurons. Relative expression levels of ZNF292 (left; ****P < 0.0001) and SGIP1, one of the top-ranked genes in GP9 (right; ***P = 0.0007). Data are presented as mean ± SEM (ZNF292: n = 6 per group; SGIP1: n = 6 control and n = 5 KD). P values were calculated using two-sided Welch’s t-test (ZNF292) or two-sided unpaired Student’s t-test (SGIP1).

Among the 209 and 258 TFs that are energy distance hits in CMs and neurons, respectively, CRISPRi KD of 72 TFs yielded significant transcriptome-wide phenotypes in both cell types (**Figure 3b**). Of these 72 TFs, 8 downregulated differentiation-related gene expression programs in both cell types (GP1_card dev_ in CMs^43^ and GP3 in neurons). The genes differentially regulated by these common TFs are generally cell type-specific (**Figure 3c**). More broadly, among the 10 perturbations with the greatest overlapping activity across CMs and neurons, 7 are chromatin-associated factors (*RCOR2*, *TADA2B*, *CHAMP1*, *SETDB1*, *RB1*, *PCGF6*, *PHF21A*) rather than sequence-specific DNA-binding TFs. This shared enrichment for chromatin regulators is consistent with findings in human genetics that chromatin modifying factors are enriched for damaging *de novo* variants in NDD/CHD cohorts^17^.

Next, we examined convergent gene program regulation between CMs and neurons by merging the datasets from both cell types and performing joint cNMF analysis. We identified 132 of 966 TF perturbations that convergently regulate common programs in both cell types (**Figure 3d,e**, **Extended Data Fig. 4a, Supplementary Table 6, Supplementary Data 2**). Notably, these TFs are modestly enriched for genes with *de novo* variants in both NDD and CHD cohort sequencing studies (5/15 versus 132/966 overall; p=0.0424, hypergeometric test)^11,17^. Among 15 TFs with *de novo* variants in NDD/CHD, 5 regulated shared targets in CMs and neurons, while the remaining 10 had cell type-specific effects (**Figure 3e; right**). These results could suggest heterogeneity in the regulatory architecture of syndromic genes. For example, patients with Noonan syndrome (OMIM:616564)^44^ exhibit both cardiac and neurodevelopmental phenotypes, and this can be caused by mutations in *LZTR1*. Our results show that *LZTR1* regulates shared gene targets in CMs and neurons, most of which are non-coding RNAs (**Supplementary Data 2**). In contrast, *KMT2A* mutations cause Wiedemann-Steiner syndrome (OMIM:605130)^45^ but *KMT2A* shares no GPs between these cell types in our experimental system.

Next, we asked if these TFs with *de novo* variants in NDD/CHD share more complex regulatory interactions between cardiomyocytes and neurons. Our analysis identified convergent regulatory relationships among three CHD/NDD genes: *ZNF292* and *SMAD4* both regulate programs containing *CHD7*. GP31, associated with *ZNF292*, and GP66, associated with *SMAD4*, share 20 genes including *CHD7* (**Figure 3f,g**). *CHD7* is itself a major pleiotropic disease gene; haploinsufficiency causes CHARGE syndrome(OMIM:214800)^46^, in which cardiac defects and developmental delay co-occur. This places a third of CHD/NDD genes downstream of two others within the same programs in both lineages.

Among TFs with shared target GPs, most shared programs move in the same direction in both lineages, but a substantial minority are discordant, and the concordant fraction varies by TF (**Figure 3h, Extended Data Fig. 4a**). For example, *de novo* variants in *ZNF292* have been reported in two human genetics studies of NDD/CHD cohorts^11,17^, and cardiac abnormalities have been described in patients with damaging *ZNF292* variants^47^. Our results also suggest that ZNF292 converges on DLX5/DLX6-AS1 regulation (**Figure 2b-c**), and a recent study demonstrated that ZNF292 is required for human cortical interneuron development and function^48^. To analyze similarities of overall DEG-based GRN structure for each node, we applied personalized PageRank analysis in a DEG-based network^19^ (**Extended Data Fig. 4b)**.

Among known CHD/NDD TFs^20,21^, We found that *ZNF292* and *ETS1* showed the greatest overlap of important nodes between each cell type (**Extended Data Fig. 4c**), and we showed that ZNF292 and SMAD4 are likely to function in parallel to co-regulate CHD7-dependent gene programs (**Figure 3f,g**). Taken together, these observations motivated us to investigate the shared regulatory role of *ZNF292* in CMs and neurons. Our Perturb-Seq analysis indicates that *ZNF292* KD decreases GP9 usage in both CMs and neurons (**Figure 3i**). Interestingly, the genes in GP9 are enriched for Gene Ontology terms relating to neuronal projection, axonogenesis, and microtubule organization, pointing to cytoskeletal organization as a process under shared TF control in both lineages^48^. We also validated the downregulation of one of the GP9 genes upon *ZNF292* KD in independent qRT-PCR experiments (**Figure 3j**), consistent with previous findings^48^. Thus, these analyses suggest that *ZNF292* contributes to CHD and NDD by acting as a pleiotropic regulator of a cytoskeletal gene program in both CMs and neurons.

### Cell type-specific regulation of transposable elements in differentiation

Transcription factors also regulate the expression of transposable elements (TEs). Unlike most cell types, some TEs are highly expressed in neuronal cells and this expression is thought to be important in development and disease^49–52^. To gain insights into the cell type-specific regulation of TEs, we identified TF-TE regulatory interactions across cardiac and neuronal contexts^53^ (**Figure 4a**). Highlighting the sensitivity of Perturb-seq, TF-TE interactions are supported by published TF binding at TEs^54^ (**Extended Data Fig. 5a,b**).

**Figure 4:**
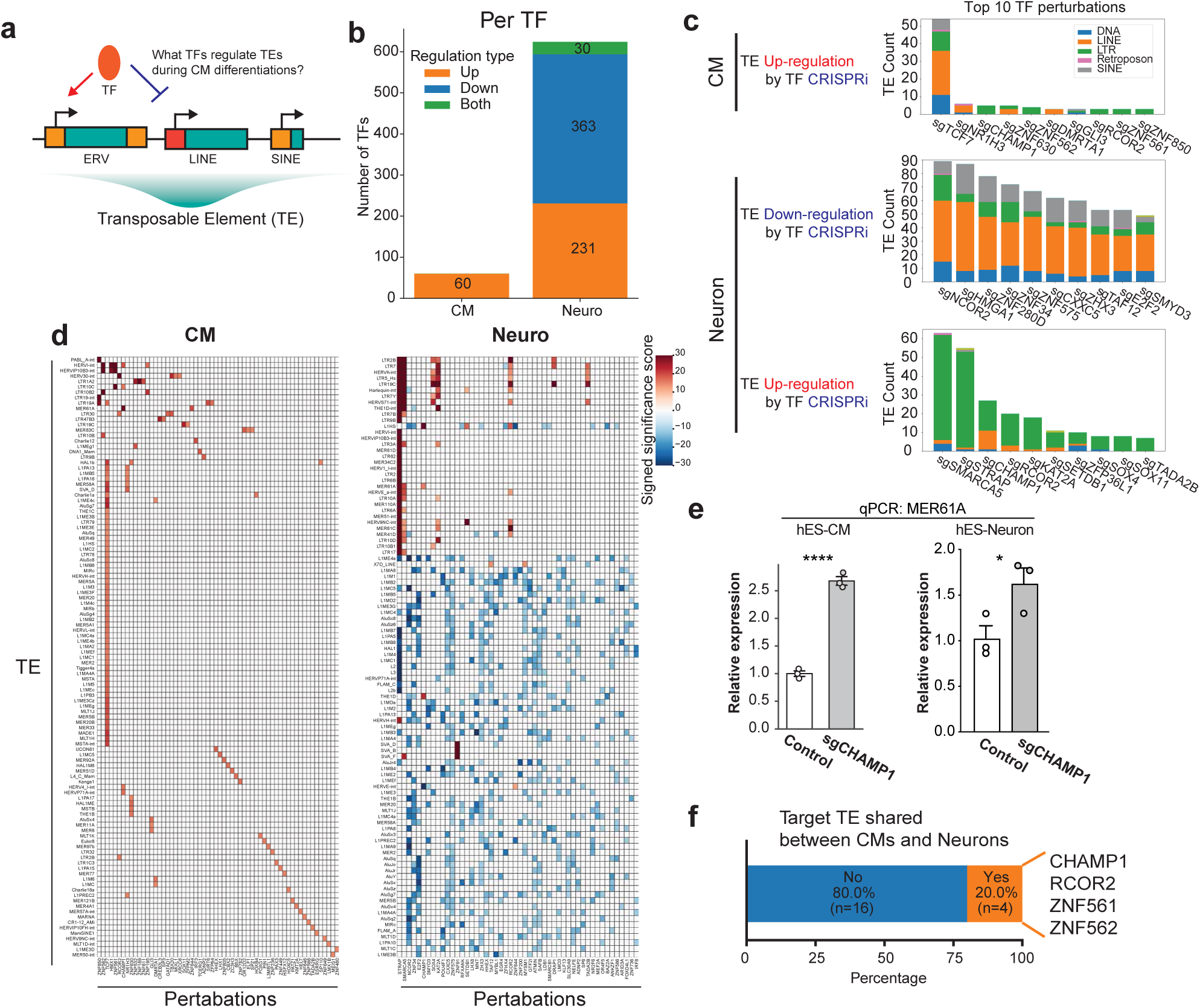
Transposable element regulation differs between neural and cardiac lineages. a. Schematic of the analysis of transcriptional regulators affecting transposable element (TE) expression during differentiation. b. Numbers of TF perturbations associated with significant changes in TE expression in cardiomyocytes and neurons. TFs are grouped according to whether their perturbation increases TE expression, decreases TE expression, or produces both responses across different TE features. c. Top 10 TF perturbations ranked by the number of affected TE features for the indicated lineage and response direction. Colors indicate TE classes. Upregulation and downregulation refer to changes following TF CRISPRi. d. Heatmaps of TF-TE associations in cardiomyocytes (left) and neurons (right) and. Rows indicate TE features, columns indicate perturbed TFs, and color indicates the signed significance score. Neuron heatmap shows only a subset of strong TE regulations. e. qPCR analysis of CHAMP1 knockdown (KD) in hES cell-derived cardiomyocytes and neurons. Relative expression levels of MER61A in CHAMP1 KD cardiomyocytes (left; ****P < 0.0001) and neurons (right; *P = 0.0484). Data are presented as mean ± SEM (n = 3 per group). P values were calculated using two-sided unpaired Student’s t-tests. f. Fraction of shared TE-regulating TFs with at least one common affected TE feature in both lineages. Four of 20 TFs (CHAMP1, RCOR2, ZNF561, and ZNF562) share at least one target TE.

We observed striking differences in TE regulation between CMs and neurons. First, the number of TFs regulating TEs in neurons (n=624) far exceeds that in CMs (n=60) (**Figure 4b**). Second, consistent with the well-known function of TFs to repress TEs in most differentiated cell types, every significant TF-TE relationship detected in CMs was repressive, with TF CRISPRi leading only to TE upregulation (60/60 TFs). In contrast, TF perturbation in neurons produced TE changes in both directions, with downregulation predominating: knockdown of 363 TFs only decreased TE expression, knockdown of 231 only increased it, whereas knockdown of 30 produced increases or decreases depending on the TE (**Figure 4b**). Across all TF-TE pairs, the asymmetry was 5-fold (2,700 down versus 549 up) (**Extended Data Fig. 5c,d**). Particularly in neurons, individual TFs can regulate many TEs. For example, *HMGA1* is a known transcriptional activator^55^ and its knockdown leads to the repression of 87 TEs (**Figure 4c**), suggesting that *HMGA1* also functions as a positive regulator of TEs in neurons. However, a small number of TFs, including *CHAMP1* and *RCOR2*, maintain a consistent repressive role at TEs in both CMs and neurons (**Figure 4d**). We confirmed this directly by qPCR in hESC-derived CMs and neurons, where *CHAMP1* CRISPRi de-repressed *MER61A* in both lineages (2.7-fold in CMs, *p<0.0001; 1.6-fold in neurons, p=0.0484) (**Figure 4e**). To further examine the cell type specificity of TE regulation, we focused on the 20 TFs that regulate TEs in both CMs and neurons (**Figure 4f, Extended Data Fig. 5e**). Interestingly, only 4 TFs (*CHAMP1*, *RCOR2*, *ZNF561*, *ZNF562*) regulate shared TE targets in both cell types (**Figure 4f**), while the remaining 16 TFs regulate non-overlapping TEs. Overall, these results highlight the striking cell type specificity of TF-TE interactions during development.

### CHD/NDD genes are dosage sensitive regulators in both CMs and neurons

Genetic studies have implicated dosage sensitive genes in developmental diseases^56^. However, these studies do not resolve the cell types affected by a gene’s haploinsufficiency or the resulting molecular phenotypes. Thus, we adopted a framework to distinguish dosage-sensitive from dosage-buffered TFs using Perturb-seq data. We defined these response patterns based on the shape of the dosage-response curve: for dosage-sensitive TFs, reductions in expression produce a proportional increase in transcriptional phenotypic magnitude, whereas dosage-buffered TFs require substantial reductions in expression to produce pronounced phenotypic effects^57^ (**Figure 5a**). For example, at 50% TF expression, a dosage-sensitive TF may exhibit 50% of the maximal phenotype, whereas a dosage-buffered TF may exhibit only 10%. To distinguish these response patterns, we fitted linear and exponential models to the dosage-response data and used the ratio of exponential to linear fitting error as a measure of dosage sensitivity (**Figure 5b**). Dosage-buffered TFs are better described by an exponential model, yielding a lower error ratio, whereas dosage-sensitive TFs are better described by a linear model, yielding a higher error ratio. As the repression efficiency of individual gRNAs is correlated between CMs and neurons (**Extended Data Fig. 6a**; Pearson’s r=0.52, p=1.53E-20), it is possible to assess how expression change of each TF affects transcriptome phenotype across two different cell types. This analysis was only possible when multiple sgRNAs exhibited a wide dynamic range of targeted TF knockdown. Among all TF perturbations, only 24 TF hits in CMs and 49 TF hits in neurons could be analyzed by our strict criteria (**Extended Data Fig. 6b, Supplementary Table 7**).

**Figure 5:**
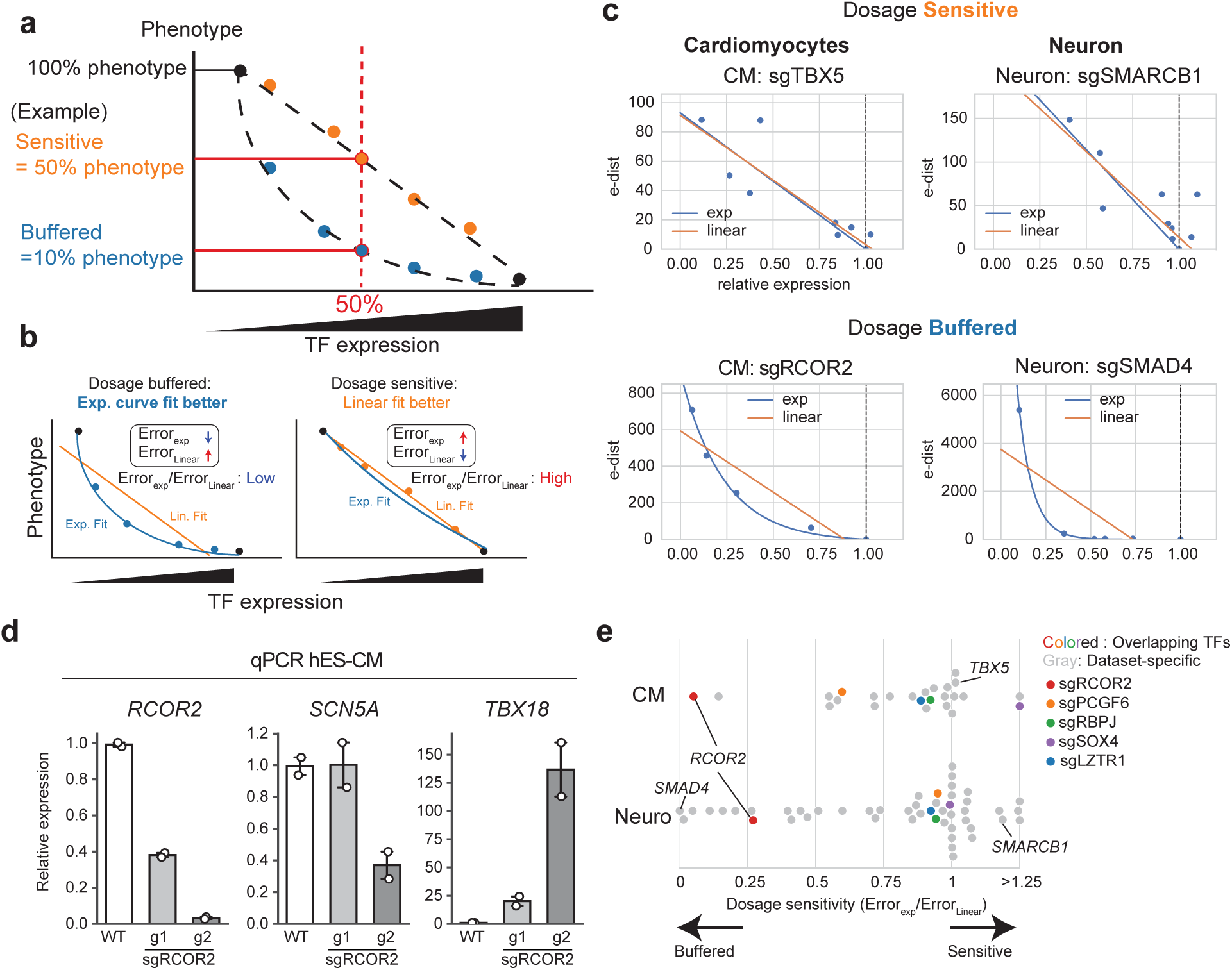
Selected regulators show similar dosage responses across neural and cardiac lineages. a. Schematic of the dose-response framework. Transcriptomic perturbation magnitude is modeled as a function of TF expression using linear and exponential fits. The ratio of exponential to linear fitting error is used as a response-shape score, with higher values indicating sensitive responses and lower values indicating buffered responses. b. Schematic of linear vs exponential curve fits at dosage buffered or sensitive perturbations. c. Examples of dose-response relationships in cardiomyocytes (TBX5 and RCOR2) and neurons (SMARCB1 and SMAD4). Each dot represents an sgRNA. The x-axis indicates relative target-gene expression, and the y-axis indicates energy distance from non-targeting gRNA perturbations. Blue and orange lines indicate exponential and linear fits, respectively. d. qPCR analysis of RCOR2, SCN5A, and TBX18 expression in hES-derived cardiomyocytes (iPSC-CMs) expressing two independent sgRNAs targeting RCOR2 (g1 and g2), compared with wild-type (WT) controls. Expression levels are presented as fold changes relative to WT controls. e. Distribution of the dosage-response score (Error_exp_/Error_Linear_) in cardiomyocytes and neurons. Shared TFs are colored and connected between datasets; dataset-specific TFs are gray. Error_exp_/Error_Linear_ is capped at 1.25

Consistent with the known dosage sensitivity of *TBX5* and *SMARCB1* in human genetics^58–60^, our analysis identified *TBX5* as dosage sensitive in CMs and *SMARCB1* as dosage sensitive in neurons (**Figure 5c**). Examples of dosage buffered TFs included *RCOR2* in CMs and *SMAD4* in neurons. We independently confirmed the dosage buffered phenotype of *RCOR2* using gRNAs of differing knockdown efficiency (**Figure 5d**). In CMs, a weaker gRNA (g1) achieved ∼60% KD and produced no change in *SCN5A* expression and only weak induction of *TBX18*, whereas a stronger gRNA (g2) achieved ∼98% KD, down-regulated *SCN5A*, and induced *TBX18* more than 100-fold.

We next performed comparative analysis between CMs and neurons. For the 5 overlapping genes where dosage impacts are analyzable in both cell types (*RCOR2*, *PCGF6*, *RBPJ*, *SOX4*, and *LZTR1*; **Extended Data Fig. 6c**), we find that the dosage response is generally similar in CMs and neurons (**Figure 5e**). For example, *RCOR2* is consistently dosage-buffered in both cell types. In contrast, *RBPJ*, *SOX4*, and *LZTR1* are consistently dosage-sensitive in both cell types. *SOX4* and *LZTR1* are notable because both are implicated in NDD and CHD. Mutations in *LZTR1* can cause Noonan syndrome^44^, and *SOX4* mutations are implicated in both neurodevelopmental disorders and Coffin-Siris syndrome(OMIM:618506) (with congenital heart defects)^61,62^. These results indicate that CHD/NDD genes can be dosage sensitive regulators in both CMs and neurons.

Finally, we note that experimentally-defined dosage estimates are not significantly correlated with the LOEUF population-level haploinsufficiency measure from gnomAD (CMs: Spearman rho = -0.362, p=0.082; neurons: rho = -0.093, p=0.525) (**Extended Data Fig. 6d,e**). However, this may be expected as haploinsufficient TFs identified by LOEUF may not be expressed in all cell types or may not function in a haploinsufficient manner in all cells. Thus, these results highlight the utility of Perturb-Seq to identify and resolve the impact of dosage sensitive genes in specific cell types.

## Discussion

In this study, we characterized shared and distinct TF regulatory networks in neurons and CMs. We find that pleiotropic TFs expressed in both cell types can have shared or cell-type-specific effects on downstream gene programs. Among shared gene program regulators, we highlight *ZNF292*, in which de novo variants have been reported in CHD/NDD cases, as an example of a disease-relevant regulator affecting the same program in both cell types^11,17,47^. We also examined the impact of pleiotropic TFs on TE regulation and dosage response. While pleiotropic TFs were detected only as repressors of TEs in CMs, they have dual roles to repress and activate TEs in neurons. Finally, pleiotropic TFs exhibit similar dosage responses across these cell types.

Our comparative analysis of TF function provides a catalog of shared and context-dependent regulatory functions in two distinct developmental lineages. Among 15 genes with de novo variants in CHD and NDD, five (*CHD7*, *EP300*, *LZTR1*, *SMAD4*, and *ZNF292*) affected shared downstream programs, whereas no shared affected programs were detected for the remaining ten under the conditions tested. This observation highlights the regulatory diversity among genes associated with overlapping phenotypes and illustrates how functional studies can distinguish their effects across cell types. *LZTR1*, which acts on shared programs here, causes Noonan syndrome, in which cardiac and neurodevelopmental features present together in the same patient, whereas *KMT2A*, which shows no shared programs, causes Wiedemann-Steiner syndrome, in which the cardiac contribution is far less consistent. A gene can therefore reach both disease cohorts either by acting on the same program in both tissues or by acting on separate programs in each, and these two routes are not distinguishable from sequencing data alone. Although pleiotropic regulators can impact shared gene programs in both lineages, their effects on TE transcription were largely cell-type-specific: only four of the 20 regulators affecting TE expression in both lineages affected at least one common TE feature. Thus, shared regulation of gene programs can coexist with distinct regulation of TE transcription, indicating that regulatory overlap does not extend uniformly to all transcriptional outputs.

Several mechanisms have been proposed to explain the co-occurrence of NDD and CHD, including environmental stress affecting both organs^22^, effects of CHD on brain development^18^, and shared genes acting independently in each developmental lineage^17^. Our comparative analysis identified 72 TFs whose knockdown significantly impacted transcriptome-wide phenotypes during both cardiac and neural differentiation. These findings support a model in which disruption of one regulator can directly impact both lineages. Future studies examining interactions between organs and environmental contributions will help clarify how these mechanisms jointly shape CHD/NDD co-occurrence.

Several limitations bound these conclusions. CRISPRi reduces transcript levels and therefore models loss of function; it does not capture gain-of-function or dominant-negative alleles, which matter for genes such as *TBX5* where both mechanisms cause disease. Both lineages were assayed at early differentiation stages, so our measurements describe regulatory architecture during lineage specification rather than in mature neurons or cardiomyocytes, and dosage thresholds may shift with developmental stage. Finally, the dosage analysis required a wide dynamic range of knockdown across multiple guides and was tractable for 24 TFs in CMs and 49 in neurons, with only five testable in both, and the conservation we report is based on those five. Extending these measurements to additional cell types, later developmental stages, and patient-derived backgrounds will determine how far the convergence we observe generalizes.

---

**Extended Data Fig. 1:**
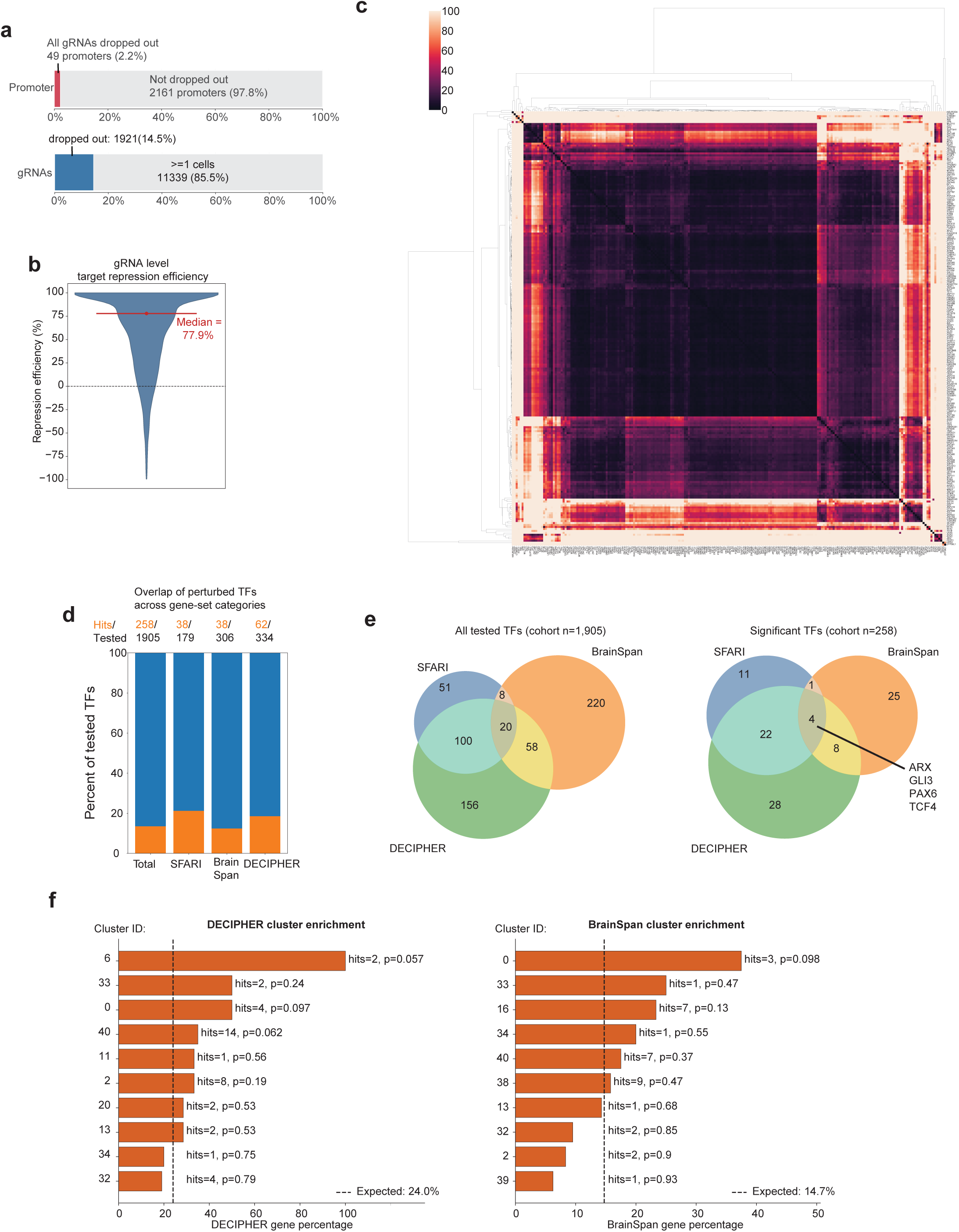
Quality control and disease-gene enrichment of the neural Perturb-seq screen. a. Recovery of targeted promoters (top) and individual sgRNAs (bottom) in the single-cell dataset. Gray indicates recovered promoters or sgRNAs; colored segments indicate dropout. b. Distribution of target-gene repression efficiency for individual sgRNAs. The red line indicates the median repression efficiency of 77.9%. c. Hierarchically clustered heatmap of pairwise energy distances between the displayed TF perturbations. Color indicates energy distance. d. Proportion of tested TFs identified as significant hits in the full screen and in the SFARI, BrainSpan, and DECIPHER gene sets. Orange indicates significant hits. Numbers above bars indicate hits/tested TFs within each category. e. Overlap of SFARI, BrainSpan, and DECIPHER gene-set membership among all tested TFs (left) and significant TF hits (right). Numbers indicate TF counts in each intersection. f. Enrichment of DECIPHER (left) and BrainSpan (right) gene sets in perturbation clusters. Dashed lines indicate the expected gene-set fractions among significant TFs. Hit counts and P values are shown.

**Extended Data Fig. 2:**
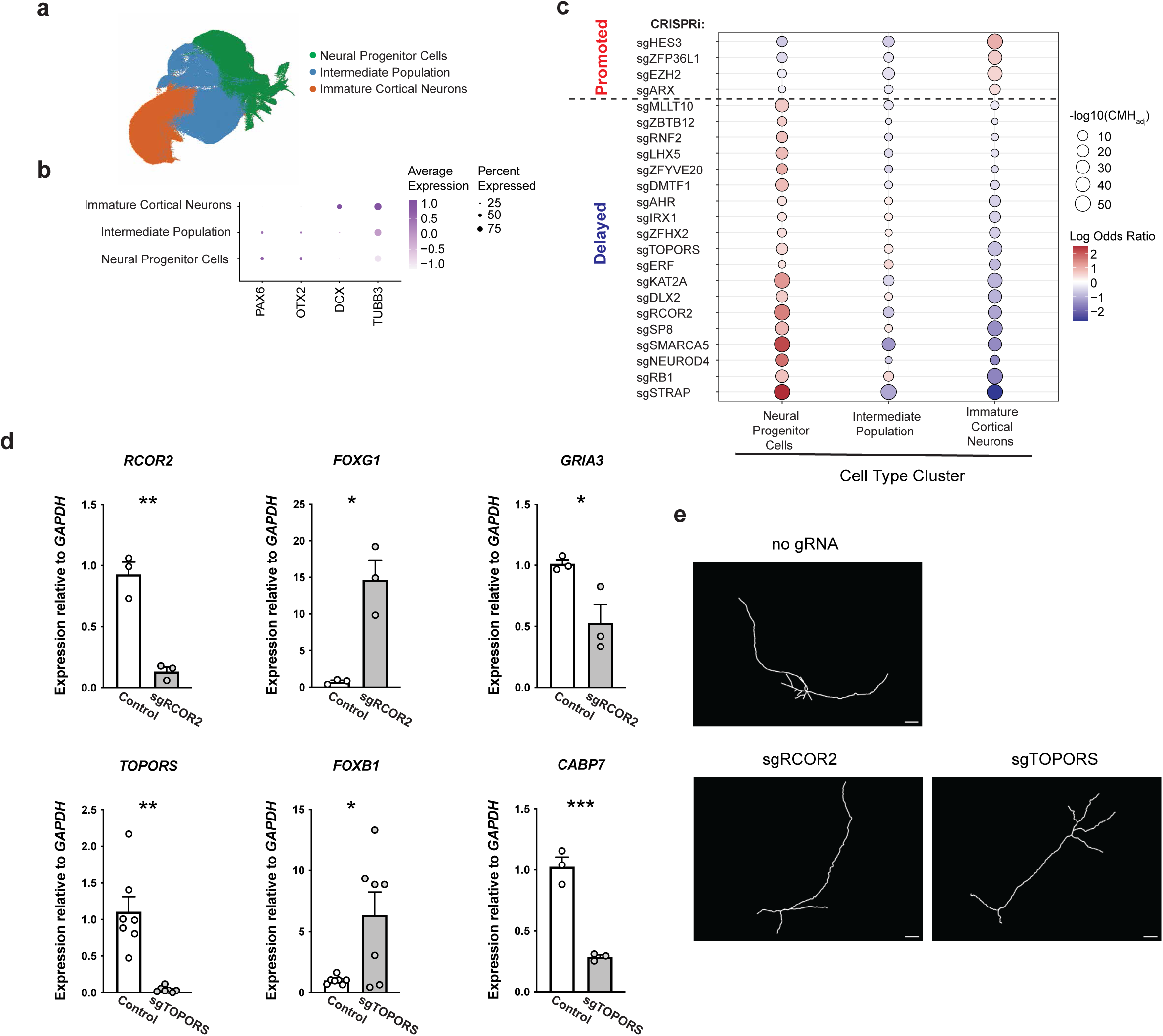
Regulator perturbations alter neural cell states and neuronal morphology. a. UMAP embedding of the neural Perturb-Seq dataset, colored by annotated cell population: neural progenitor cells, intermediate population, and immature cortical neurons. b. Dot plot showing PAX6, OTX2, DCX, and TUBB3 expression in each population. Dot size indicates the percentage of cells expressing each gene, and color indicates scaled average expression. c. Dot plot showing changes in cell-population abundance following selected TF perturbations. Color indicates the log odds ratio, and dot size indicates -log10(adjusted P value) from the Cochran-Mantel-Haenszel test. Perturbations associated with promoted or delayed differentiation are indicated. d. qRT-PCR validation of *RCOR2* and *TOPORS* knockdown (KD): *RCOR2* (*P* = 0.0018; n = 3 Ctrl, 3 KD two-tailed unpaired t-test) and *TOPORS* (*P* = 0.0020; n = 7 Ctrl, 7 perturbed, Welch’s t-test). Values are mean ± SEM. For key DEG gene validations: FOXG1 (P =0.0355; n = 3 ctrl, 3 perturbed, Welch’s t-test), GRIA3 (n=3 ctrl, 3 perturbed; *P=0.0355, unpaired t test), *FOXB1*(*P* =0.0293; n = 7 ctrl, 7 perturbed, Welch’s t-test), CABP7 (n=3 ctrl, 3 perturbed; ***P=0.0008, unpaired t test) e. Representative neuronal tracings of GFP-transfected Ctrl, *RCOR2* KD, and *TOPORS* KD neurons. Scale bars, 20 μm.

**Extended Data Fig. 3:**
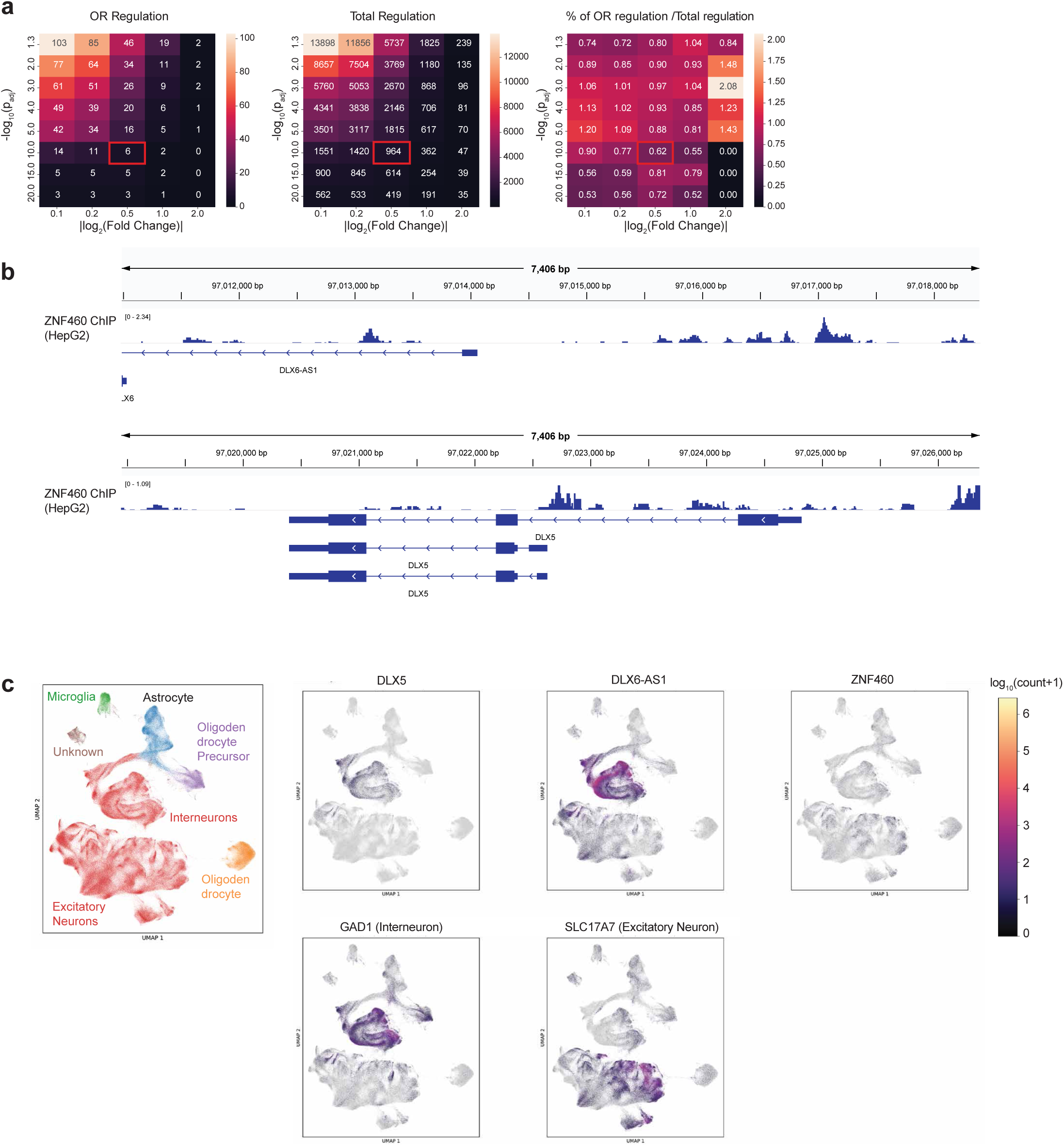
Analyses of the DLX-associated gene regulatory program. a. Heatmap showing (Left) number of sgOR gene(negative control)-GP regulations, (Middle) number of TF gene-GP regulations, and (Right) percentage of OR genes regulation in total GP regulation at different thresholds. |log_2_(FC)|>0.5 and padj<1E-10 was selected. b. Genomic tracks showing ZNF460 ChIP-seq signal in HepG2 cells at the DLX6-AS1 and DLX5 loci, from top to bottom. Gene annotations and genomic coordinates are shown. c. UMAP embedding of human prenatal and postnatal cortex^42^, colored by cell-type annotation, together with feature plots for DLX5, DLX6-AS1, ZNF460, GAD1, and SLC17A7. Color indicates log10(count + 1).

**Extended Data Fig. 4:**
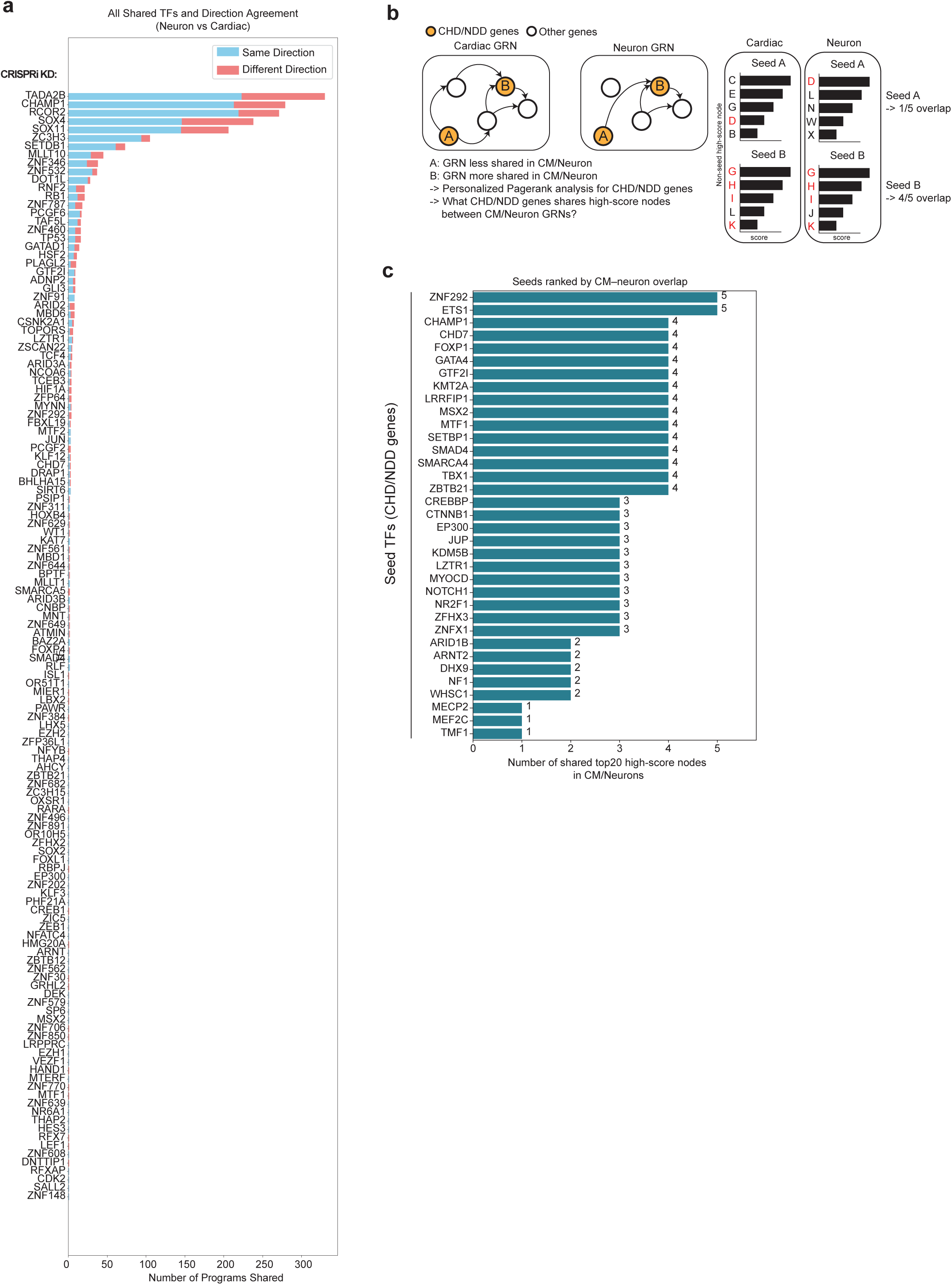
Cross-lineage network analysis of disease-associated regulators. a. Numbers of shared gene programs affected by each displayed TF perturbation in cardiomyocytes and neurons. Blue and pink indicate changes in the same and different directions, respectively. b. Schematics of shared important node analysis. Quantify the important node around a specific node by personalized Pagerank, and test the overlap of top important nodes between CMs and neuron DEG-based networks. c. Barplot showing overlap of the 20 important nodes from network analysis between CM and neuron DEG-based networks.

**Extended Data Fig. 5:**
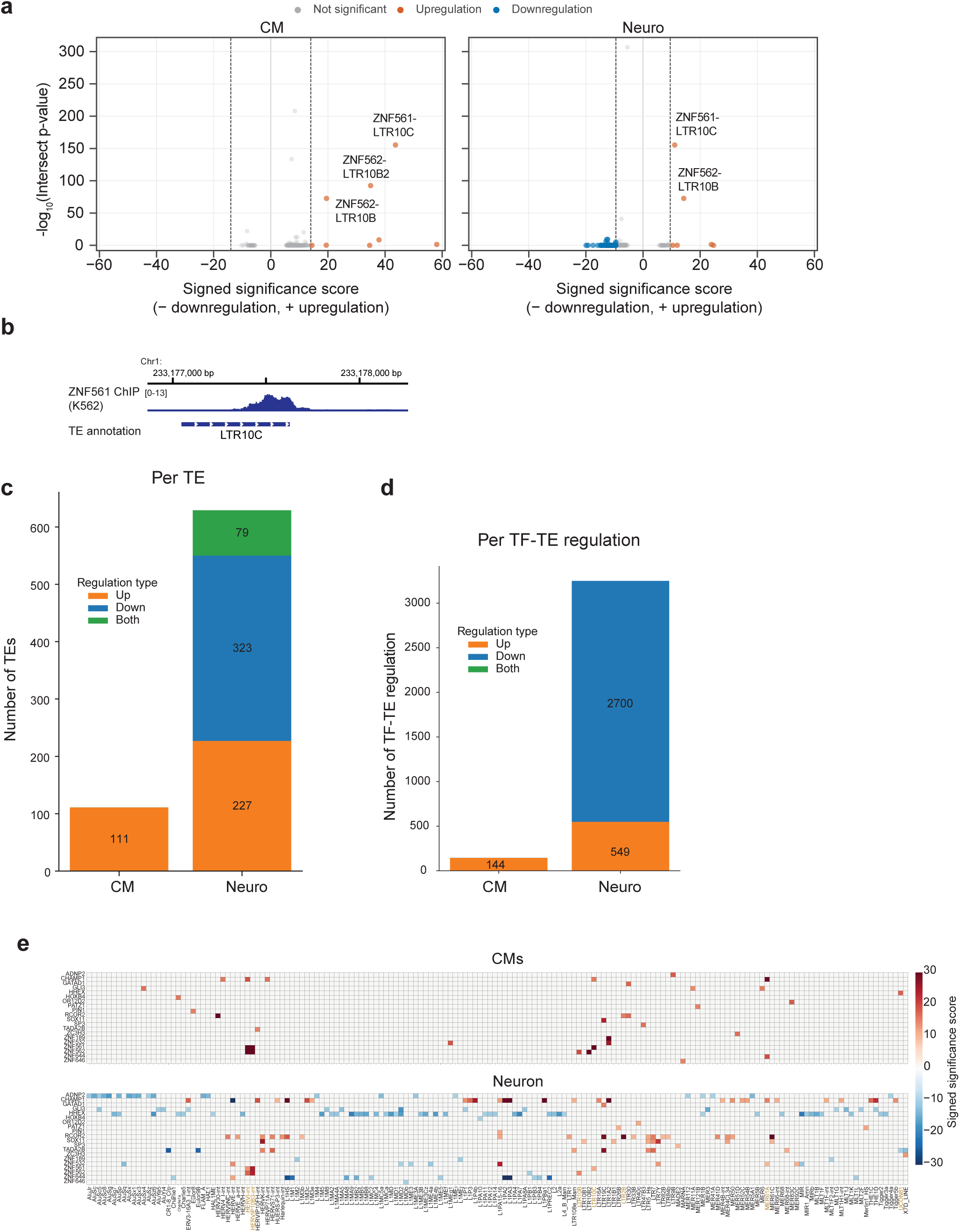
Analyses of lineage-dependent transposable element regulation. a. Scatterplots summarizing TF-TE associations in cardiomyocytes (left) and neurons (right). The x-axis indicates the signed significance score, and the y-axis indicates -log10(intersection P value). Orange and blue indicate TE upregulation and downregulation following perturbation, respectively; gray indicates non-significant associations. Selected ZNF561- and ZNF562-associated TE features are labeled. b. Genomic track showing ZNF561 ChIP-seq signal in K562 cells at an LTR10C element on chromosome 1. TE annotation is shown below. c. Numbers of TE features significantly affected by TF perturbations in cardiomyocytes and neurons. Colors indicate features with increased expression, decreased expression, or both responses across different perturbations. d. Numbers of significant TF-TE associations in cardiomyocytes and neurons, grouped by the direction of TE-expression change following TF perturbation. e. Heatmaps showing TE-expression responses to the 20 shared TF perturbations in cardiomyocytes (top) and neurons (bottom). Rows indicate perturbed TFs, and columns indicate TE features. Color indicates a signed significance score, with positive values for increased and negative values for decreased TE expression after perturbation.

**Extended Data Fig. 6:**
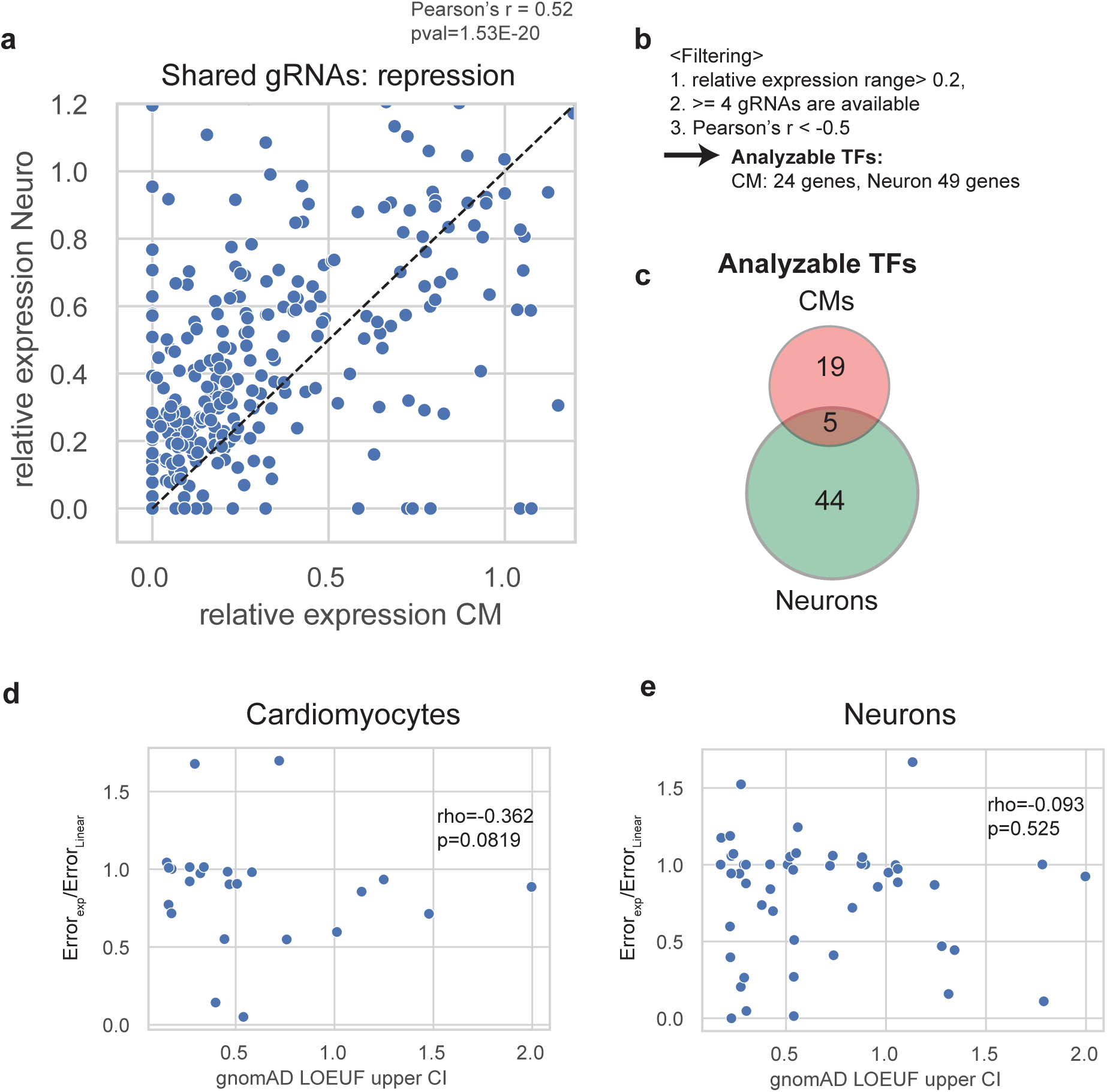
Cross-lineage knockdown efficiency and dosage-response comparisons. a. Comparison of relative target-gene expression for sgRNAs shared between the cardiomyocyte and neural datasets. Each dot represents an sgRNA; the dashed line indicates equal relative expression. b. Filtering strategy for dose-response analysis. TFs were retained if the range of relative target-gene expression exceeded 0.2, at least four sgRNAs were available, and Pearson correlation between relative expression and energy distance was below -0.5. The analysis retained 24 TFs in cardiomyocytes and 49 TFs in neurons. c. Overlap of TFs meeting the analysis criteria in the two lineages. Five TFs are shared between the cardiomyocyte and neural datasets. d. Relationship between gnomAD LOEUF and the dosage-response score in cardiomyocytes. Each dot represents a TF. Spearman correlation and its P value are shown. e. Relationship between gnomAD LOEUF and the dosage-response score in neurons, displayed as in panel d.

## SUPPLEMENTARY TABLES

Supplementary Table 1: List of sgRNAs used in TF Perturb-Seq screen.

Supplementary Table 2: Summary of gRNA dropouts

Supplementary Table 3: Summary of e-dist analysis

Supplementary Table 4: Summary of e-dist 2D embedding and clustering

Supplementary Table 5: top300 genes of each gene program in neuron dataset

Supplementary Table 6: top300 genes of each gene program in CM/neuron integrated dataset

Supplementary Table 7: Summary of dosage analysis for analyzable genes

Supplementary Table 8: qPCR primers and gRNAs used in this study

Supplementary Data 1: Summary of gene program regulation in Neuron

Supplementary Data 2: Summary of gene program regulation in CM/neuron integrated dataset

## Method

### Experimental details

#### Cell culture

Human pluripotent stem cells (H9) are cultured as previously described^63^. In short, H9 cells were maintained under feeder-free conditions in mTeSR plus medium (STEMCELL Technologies) and incubated at 37°C with 5% CO2. For Perturb-Seq, we used the H9-CLYBL-dCas9-KRAB cell line^64^. For individual gene KD, gRNA used in this study is listed in **Supplementary Table 8**.

#### Neuronal differentiation

Neuronal differentiation was performed using a modified version of the protocol described by Qi et al., 2017^65^. Briefly, hESCs were seeded on Matrigel-coated plates or 12 mm coverslips at a density of 200,000 cells/cm2 or ∼80-90% confluence. The culture medium (mTeSR) was replaced with KSR medium, consisting of 17:3 knockout DMEM to knockout serum replacement, 1 mM glutamine, 100 µM MEM non-essential amino acids, and 0.1 mM β-mercaptoethanol. On differentiation days 0 and 1 (D0, D1), the medium was supplemented with 250 nM LDN193189, 10 µM SB431542, and 5 µM XAV939. On D2 and D3, the medium was further supplemented with 8 µM PD0325901, 10 µM SU5402, and 10 µM DAPT. On D4 and D5, the medium was gradually transitioned by replacing one-third of the KSR medium with N2 medium supplemented with B27, while maintaining the composition of the D2-D3 medium. On D6 and D7, the KSR ratio was adjusted to 1:2, and LDN193189, SB431542, and XAV939 were omitted. Medium was changed every 24 hours from D0 through D7. On D8, immature cortical neurons were dissociated with Accutase for 30 minutes at 37C and replated in neuronal medium consisting of Neurobasal medium supplemented with B27, 20 ng/ml BDNF, 0.5 mM dibutyryl cAMP, and 0.2 mM ascorbic acid, with PD0325901, SU5402, and DAPT. Cells were seeded onto 12 mm coverslips coated with poly-L-ornithine (15 µg/ml), mouse laminin I (1 µg/ml), and fibronectin (2 µg/ml) in PBS for 24 hours at 37oC at a density of 300,000 cells/cm2. The medium was completely replaced with a fresh neuronal medium on D9 and D11, and every 3-4 days thereafter. On D20, neurons were sparsely transfected with a GFP-expressing plasmid (pCAG-EGFP) using Lipofectamine 2000 (Invitrogen). Conditioned medium was temporarily replaced with serum- and antibiotic-free medium containing DNA-Lipofectamine complexes (1 µg plasmid DNA per well) for 2 hours. The conditioned medium was then returned to the cultures for a 24-hour recovery period. Cells were collected at different time points for downstream analyses. For Perturb-seq and RNA extraction, D6 cells were dissociated with Accutase for 30 minutes at 37C. For quality control, D6 cells grown on coverslips were fixed with 4% paraformaldehyde for 15 minutes at room temperature with shaking and stored in cold PBS for immunocytochemistry. For immunofluorescence analyses, D21 neurons were fixed and stored using the same procedure.

#### Cardiac differentiation

H9 cells are differentiated to cardiomyocytes as previously described^66^. In short, cells are cultured with 3 or 4 µM CHIR99021 supplemented CDM3 (RPMI 1640; 0.5 mg/ml human albumin, ScienCell OsrHSA; 211 µg/ml L-ascorbic acid 2-phosphate) for 48 hr followed by 2 µM Wnt-C59 supplemented CDM3 for 48 hr with subsequent media changes every 2 days with CDM3 alone. On day 12 post-differentiation, samples were washed with DPBS and dissociated to single cells with Accutase.

#### Immunohistochemistry

Immunostaining was performed for differentiation quality control and to assess the effects of perturbations on neuronal development. Cells were grown on coverslips, fixed, and permeabilized with 0.5% Triton X-100 in PBS (PBS-T) for 5 minutes at room temperature.

Coverslips were blocked with blocking buffer (5% normal goat serum in 0.1% PBS-T) for 1 hour at room temperature and subsequently incubated overnight at 4oC with primary antibodies diluted in blocking buffer. The primary antibodies used were OCT3/4 (Santa Cruz, sc-5279, 1:100), DCX (Invitrogen, 48-1200, 1:200), GFP (Abcam, 1018753-39, 1:500), and TUJ1 (Covance, MRB-435P, 1:500). Following primary antibody incubation, coverslips were washed and incubated with secondary antibodies (Alexa Fluor 488, Alexa Fluor 555, and Alexa Fluor 647; Invitrogen) diluted 1:1000 in blocking buffer for 1 hour at room temperature. Coverslips were mounted onto slides using an antifade mounting medium containing DAPI (Vector Laboratories). Immunofluorescence images were acquired using a Zeiss LSM880 confocal microscope with a 20X objective. Images were processed and analyzed using the Simple Neurite Tracer plugin (SNT, v4.2.1) in Fiji (ImageJ v2.14.0/1.54f). Data were assessed for normality using the Shapiro-Wilk test to determine the appropriateness of parametric testing. An F-test was used to assess equality of variances and to determine whether an unpaired t-test or Welch’s t-test was appropriate. Statistical analyses were performed using GraphPad Prism.

#### qRT-PCR

Total RNA was extracted from hESCs and day 6 neuronal cultures. Superscript III First-Strand Synthesis System (Invitrogen) was used to reverse transcribed 2 µg of RNA into cDNA. Quantitative real-time PCR was performed using PowerUp SYBR Green Master Mix (2X; Applied Biosystems) and the gene-specific primers listed in **Supplementary Table 8**.

#### Design of sgRNA library

sgRNA sequences are from Replogle et al^67^. 6 gRNAs per region are used for each transcript. We included 600 non-targeting gRNAs and 600 targeting gRNAs as a control in the final library (**Supplementary Table 1)**.

### Perturb-Seq

Library construction, virus packaging, virus transduction and single cell RNA-Seq were performed as previously reported^63^. Briefly, DNA oligos (Twist Bioscience) are cloned into LentiGuide(10X)-BFP-Puro (LW203), and electroporated in Endura Duo competent cells (Lucigen). For virus packaging, 8µg of these plasmids are transfected in HEK293T with the 6µg of PMD2.G and 2µg of psPAX2 (Addgene ID: 12259 and 12260). The media is changed the next day and viruses are collected after 48hr of media change. H9-CLYBL-dCas9-KRAB cells were transduced with these viruses at 80% confluency using the standard protocol, followed by BFP-positive sorting and 2 weeks culture. These cells proceed to the neural differentiation. For scRNA-Seq, cells were loaded onto a Next GEM Chip N with hash-tag oligo superloading^63,68^. Raw data were processed according to the manufacturer (10x Genomics, User Guide, CG000513).

### Analysis details

#### scRNA-seq data pre-processing, filtering low-quality cells and doublets

We used our in-house preprocessing pipeline Perturb-Seq-Processing-Pipeline available on GitHub (https://github.com/Hon-lab/Perturb-Seq-Processing-Pipeline/). In short, we mapped the transcriptome to hg38 with Cell Ranger (version 7.0.0, 10x Genomics). Cells with low UMI count or higher than 20% mitochondrial content were removed, as well as genes with fewer than 1 counts. Also, gRNAs and HTO are assigned to cells using FBA^69^. Singlet cells (only 1 HTO) with at least 1 gRNA are used in the following analysis. For visualization, we applied UMAP based on 50 principal components from principal component analysis (PCA).

#### Energy distance analysis and Removing outlier gRNAs

Energy distance analysis and outlier gRNA removal was performed as previously described^43^. We implemented this calculation using pytorch to boost speed with the Tesla V100 32GB (see code availability). DECIPHER Developmental disorder genes^33^ are downloaded from G2P website as of Jul 10th, 2026. BrainSpan Nervous system development genes^34^ are downloaded from https://www.brainspan.org/.

#### Detecting significant hit regions

After removing outlier gRNAs we performed a permutation test using energy distance as described^70,71^. In short, we calculate energy distance between cells with non-targeting control gRNAs and cells with targeting gRNAs. For 1 batch, we randomly subsampled 2000 non-targeting cells to speed up computation, and 1000 permutations were performed per batch. We repeated this step for 20 batches to avoid a bias effect on choice of background non-targeting cells. In total 20000 permutations were tested per target. To note, p-values are consistent among different sets of 2000 non-targeting cells. In this study, perturbations whose permutation-based p-value ≤ 0.001 are referred to as significant hits.

#### Association analysis, clustering, and embedding of perturbations

Within significant TF hits, we calculated energy distance between perturbations. Clustering of these significant hits was performed in the following method. First, distance matrices from energy distance analysis are embedded in high dimension space with Isomap (implemented by sklearn.manifold.Isomap). After embedding in high dimension space with Isomap, we clustered perturbations using affinity propagation (implemented by sklearn.cluster.AffinityPropagation) in Isomap embedded space to find clusters in an unbiased way without defining the number of clusters. 2D embedding for visualization was performed by t-SNE.

#### Cell proportion analysis

To determine whether individual gene perturbations significantly altered cell type proportions compared with NTC, we adapted the statistical framework developed for pooled single-cell CRISPR screens by Li et al., 2023^72^. Briefly, we performed a Cochran-Mantel-Haenszel (CMH) test stratified by sequencing library to evaluate the overall odds ratio for each perturbation-cluster pair. Raw P values were adjusted for multiple testing using the Benjamini-Hochberg method. To distinguish biological effects from technical variation, we constructed a cluster-specific empirical null distribution. We performed 100 permutations in which cell barcode labels were randomly shuffled relative to the sgRNA count matrix, and pseudo-target perturbations were generated by randomly sampling sets of 6 sgRNAs. For each permutation, stratified CMH tests were recalculated to generate cluster-specific empirical null distributions. Observed log odds ratios were standardized relative to the corresponding cluster-specific null distribution to compute an empirical t statistic. Empirical P values were then calculated from these distributions and adjusted for multiple testing using the Benjamini-Hochberg method. Perturbations with both a multiple-testing-adjusted CMH P < 0.05 and a multiple-testing-adjusted empirical P < 0.05 were considered to significantly alter cell proportions.

#### Gene programs analysis

Gene program analysis was performed with consensus non-negative matrix factorization (cNMF)^37^. cNMF was run for 100 iterations for top 2000 highly variable genes using 0.1 as clustering metric cutoff. The optimal k (k=250) was identified based on unique gene ontology terms^73^, significant perturbations identified, and recovery of a rare perturbation (REST) as a positive control.

##### Significant perturbation calculation

cNMF assigns a score for each cell for every program. The mean score was calculated for each target for each program. Similarly the mean score was calculated for non-targeting control. Log_2_ fold change was calculated between targeting and non-targeting for every program. Mann-Whitney U test for cell-level usage was performed to determine significance and Benjamini-Hochberg for adjusted p-value. For **Figure 1f**, adjusted P-value of 0.05 was used as a cutoff.

#### Gene programs analysis for pleiotropic effects

Gene program analysis for pleiotropic effects was performed with cNMF with both Cardiomyocyte and neuron cells. RNA-Seq matrices of cardiomyocytes and neurons were concatenated by gene columns, and this combined matrix runned through cNMF for 20 iterations for top 2000 highly variable genes using 0.2 as density threshold. The optimal k ( k = 1000) was chosen based on unique gene ontology terms^73^. Significant perturbation was calculated by each cell type separately using the same threshold as gene programs analysis.

#### Network analysis

Gene regulatory networks were constructed separately for cardiomyocytes and neurons from perturbation-associated differentially expressed genes (DEGs). Each perturbed regulator was connected to its DEGs by undirected, unweighted edges, irrespective of the direction of expression change. Disease-associated genes were classified into three mutually exclusive groups comprising 182 genes associated with both congenital heart disease (CHD) and neurodevelopmental disorders (NDDs), 578 CHD-only genes and 1,003 NDD-only genes, yielding 1,763 unique genes in total^20,21^.

Personalized PageRank (PPR) was calculated separately for each seed gene in each network using a damping factor of 0.85 and a personalization distribution concentrated entirely on the seed. At each step, the random walk followed an edge to a neighboring node with probability 0.85 and returned to the seed with probability 0.15. To assess shared network neighborhoods across lineages, nodes were ranked by PPR score separately in the cardiomyocyte and neuronal networks for each CHD/NDD seed gene. The seed itself was excluded, and the 20 highest-scoring nodes in each network were selected. The number of nodes shared between these two sets was used to quantify cross-lineage neighborhood overlap (**Extended Data Fig. 4b,c**).

#### Differential expression (DE) analysis

pySpade (version 0.1.6) is used to calculate differentially expressed genes^74^. pySpade ‘process’ function takes the output files from our in-house pre-processing pipelines. The randomization method of the DErand function is set to be ‘equal’ for all the datasets. Complementary cells are used in the background sets except time-course datasets. Non-target cells are the background in time-course datasets. All hits reported are FDR < 0.1, with fold change >20% as cutoff, and genes expressed in at least 5% of cells.

### Transposable element (TE) analysis

scRNA-Seq transcriptome reads were mapped with scTE^53^. Differentially expressed TEs were detected by pySpade^74^. The phylogenetic distribution and family of each TE is annotated from Dfam 3.3^75^.

### ChIP-Seq analysis

ZNF460 ChIP-Seq data shown in **Extended Data Figure 3b** is downloaded from the ENCODE consortium (https://www.encodeproject.org/experiments/ENCSR261UIH/). ZNF561 ChIP-Seq data shown in **Extended Data Figure 5b** is downloaded from the ENCODE consortium (https://www.encodeproject.org/experiments/ENCSR350GZC/).

### TF dosage analysis

We performed energy distance analysis for each gRNA using 2,000 randomly selected cells carrying non-targeting gRNAs as a reference. We excluded gRNAs assigned to fewer than 30 cells. We then identified transcription factors (TFs) eligible for dosage analysis using the following criteria: (1) at least four gRNAs remained analyzable after filtering; (2) the dynamic range of normalized expression (maximum − minimum) was greater than 0.2; (3) the Pearson correlation coefficient between normalized expression and energy distance was less than −0.5; and (4) constraint information was available in the gnomAD database. After filtering, 24 TFs remained in CMs and 49 TFs remained in neurons. The main limiting criterion was the expression dynamic range for each TF, as most gRNAs showed efficient knockdown. We fitted the relationship between relative expression and energy distance using two two-parameter functions: a linear function, *y* = *a*(*x* − 1) + *b*, and an exponential function, *y* = *a*[*exp*(−*b*(*x* − 1)) − 1], where *y* represents energy distance and *x* represents relative expression. Relative expression was calculated as the mean expression in cells carrying a given gRNA divided by the mean expression in cells carrying non-targeting gRNAs. Both functions were fitted by least squares using the curve_fit function in scipy.optimize. Non-targeting controls were included in both fits at a relative expression of 1 and an energy distance of 0. Fitting errors were quantified using mean squared error (MSE). Details can be found in the code, deposited on github (see code availability). For the comparison between dosage sensitivity and the gnomAD database, we used transcripts marked as “canonical” in the gnomAD v4.1.0 database.

## Data and code availability

Any additional information required to reanalyze the data reported in this paper is available from the lead contact upon request.

Code used for analyses are deposited at: https://github.com/Hon-lab/TF-Perturb_Neuro

Raw sequencing files and processed data are deposited at https://data.igvf.org/analysis-sets/IGVFDS7752BEFX/

## Acknowledgements

We acknowledge the BioHPC computational infrastructure at UT Southwestern for providing HPC and storage resources that have contributed to the research results reported within this paper. This work is supported by NIH (UM1HG011996, R01HL136604, R01HL151650, R01HL176998, R35GM145235), the Welch Foundation (I-2103-20250403), the Walter and Lillian Cantor Foundation, American Heart Association (26POST1557151), and the Green Center for Reproductive Biology.

## Declaration of interests

The authors declare no competing interests.

## Author contributions

- Data analysis: Chikara Takeuchi, Ashlesha Gogate, Mpathi Nzima
- Perturb-Seq experiment: Huan Zhao, Lei Wang, Wei-Chen Chen
- Validation experiments: Wei-Chen Chen, Sushama Sivakumar, Minnie Deng
- Writing: Chikara Takeuchi, Nikhil V. Munshi, Maria H. Chahrour, Gary C. Hon
- Ideation: Nikhil V. Munshi, Maria H. Chahrour, Gary C. Hon

## Notes

### Competing Interest Statement

The authors have declared no competing interest.

